# Loss of spinal inputs with ageing can cause increased muscle contraction variability during locomotion

**DOI:** 10.64898/2026.12.18.775134

**Authors:** Myriam Lauren de Graaf, Manuel Beiran, Heiko Wagner, Charlotte Le Mouel

## Abstract

Older adults walk with increased stride-to-stride variability across various kinematic variables, which is associated with a greater risk of falling. We aimed to determine whether this increase is also present in muscle contraction and, if so, whether changes in spinal circuits could explain it. We quantified inter-stride EMG variability in two public datasets of treadmill and overground walking, and found that it indeed increases with age. To determine the influence of spinal changes, we modelled spinal pattern formation using balanced recurrent neural networks, driven by a rhythmic input representing the combined effect of the rhythm generator, descending inputs and sensory feedback. We analysed the networks theoretically using dynamical mean-field theory and through simulations where we trained a linear readout to reproduce mean muscle activation patterns from treadmill walking. We found that either an increase in the strength of the recurrent connections or a decrease in the strength of the external input could recreate the experimental difference. The model further predicts that this increase is shared across muscles, which both experimental datasets support. Ageing is associated with a loss of descending and sensory input to the spinal cord, whereas there is no evidence that intraspinal connections become stronger. Our results thus indicate that a loss of spinal input may contribute to the increased locomotor variability in older adults. This suggests avenues for intervention: constant input to the spinal cord, for example through vibrating insoles, could reduce variability across all muscles and potentially lower fall risk.

## 1 Introduction

Stable forward progression during locomotion relies on the ability to generate consistent gait cycles. Yet even under steady-state conditions, no two strides are identical. This variability does not just represent noise, but is thought to reflect our ability to adequately deal with changes in environmental circumstances or task demands (Stergiou & Decker, 2011). Too much variability, however, could indicate unstable gait and has been associated with increased fall risk in older adults (Dubbeldam et al., 2023; Hausdorff et al., 2001; Hollman et al., 2007; Maki, 1997). Gait variability has consequently become an important marker of the stability and adaptability of the locomotor system.

A large body of evidence indicates that locomotor variability is increased in older adults. Compared with younger adults, older adults show greater variability in step duration (Hausdorff et al., 2001; Rössler et al., 2024), step length (Guimaraes & Isaacs, 1980), step width (Beauchet, Allali et al., 2009; Skiadopoulos et al., 2020), ankle force (Gamwell et al., 2022) and velocity (Hollman et al., 2007). This difference might be partially attributable to differences in walking speed, since slower speeds are associated with higher variability in stride time in younger adults (Beauchet, Annweiler et al., 2009). However, differences between age groups persist even when the walking speed is matched (Kang & Dingwell, 2008; Kowalski et al., 2022). Taken together, these findings point to a broad, age-related increase in locomotor variability that is consistently observed at the kinematic and kinetic level.

The causes of this increased variability appear to be multifactorial: reduced muscle strength (Brach et al., 2008; Callisaya et al., 2010; Jayakody et al., 2018), longer reaction times (Callisaya et al., 2010) and poorer executive function (Brach et al., 2008; Martin et al., 2013) have all been associated with greater gait variability in older adults. Recent evidence suggests a key role of central neural mechanisms (Centner et al., 2026), including in the spinal cord. The rhythmic patterns underlying locomotion are believed to be generated by central pattern generators (CPGs) in the spinal cord (Delcomyn, 1980; Grillner & Wallén, 1985; Grillner et al., 1998; Ijspeert, 2008; Ivanenko et al., 2006). These are thought to be organised in two levels: a rhythm generator, which sets the timing of the locomotor cycle, and a pattern formation network, which distributes this rhythm into the activation patterns of individual motoneuron pools (McCrea & Rybak, 2008; Rybak et al., 2006). Ageing affects this spinal circuitry at several levels. Structurally, spinal motoneurons may be lost (Cheung & Fogarty, 2026), they receive fewer excitatory synaptic inputs (Castro et al., 2023; Maxwell et al., 2018), motor units become fewer and larger (Geertsen et al., 2017; Hunter et al., 2016; Piasecki et al., 2016), and spinal grey matter atrophies (Landelle et al., 2026). Functionally, the synaptic input to motoneurons becomes reduced (Guo et al., 2024) and more variable (Castronovo et al., 2018), motor unit discharge rates become more variable (Laidlaw et al., 2000), reciprocal inhibition appears to be reduced (Geertsen et al., 2017; Kido et al., 2004), and spontaneous spinal cord activity increases in amplitude and variability (Landelle et al., 2026). However, it remains unclear how these alterations translate into increased locomotor variability, because the dynamics of the rhythm-generating circuitry cannot be measured directly in humans.

Age-related alterations in spinal circuitry may impact locomotor variability through an increase in the variability of muscle contractions, which is the final output of the spinal circuitry. In humans, motor unit activity can only be recorded during isometric (and slowly lengthening or shortening) contractions. Under these conditions, low-frequency fluctuations in the common synaptic input to motoneurons increase with age (Castronovo et al., 2018), and such fluctuations are associated with greater force variability (Castronovo et al., 2018; Feeney et al., 2018). During locomotion, muscle contractions can instead be recorded using surface electromyography (EMG). Here, Kang and Dingwell (2009) reported greater inter-stride variability in older adults for the tibialis anterior and biceps femoris, but not for the vastus lateralis or gastrocnemius, while Bailey et al. (2019) showed increased variability with age in the rectus femoris, but not in the tibialis anterior and gastrocnemius lateralis. These findings suggest that ageing of the spinal circuitry may indeed cause an increase in locomotor variability through increased variability of muscle contractions, although conclusive evidence is missing.

Modelling can provide a mechanistic description for how age-related changes in spinal circuitry affect locomotor variability. Recurrent neural network models with random connectivity are particularly suited to study centrally generated fluctuations, as they are known to generate chaotic fluctuations even in the absence of external noise (Sompolinsky et al., 1988). The amplitude of these chaotic fluctuations grows with the typical strength of the recurrent connections (Sompolinsky et al., 1988). Strong external input, on the other hand, can quench these fluctuations (Rajan et al., 2010; Takasu & Aoyagi, 2024). The dynamics of such random network models have been leveraged for computation in reservoir computing approaches. Reservoir computers are a class of networks in which the recurrent and input connections are randomly generated and kept fixed, forming a *reservoir* of neurons, and only the weights of a linear readout are trained to produce a desired output (Jaeger, 2001; Verstraeten et al., 2007). Similar reservoir models have been used to generate rhythmic locomotor patterns (De Graaf et al., 2025; Sussillo & Abbott, 2009; Wyffels & Schrauwen, 2009). This modelling approach can be used to identify which central changes are likely to drive the experimentally observed increase in variability with ageing.

In this study, we first test whether inter-stride EMG variability during walking is increased in older compared to younger adults. To this end, we quantify EMG variability across multiple lower-limb muscles in two independent datasets: one recorded during treadmill walking and one during overground walking. Next, we investigate whether central spinal mechanisms could account for the observed changes in EMG variability. Specifically, we model the spinal pattern formation network as a balanced recurrent neural network receiving a rhythmic external input representing the rhythm generator, together with sensory feedback and supraspinal input. We hypothesise that parameter changes that increase internally generated “noise” in the CPG will increase EMG inter-stride variability across all muscles. To test this, we first use dynamical mean-field theory (DMFT) to determine how two critical parameters (the strength of the recurrent connections and external input) affect the amplitude of internally generated fluctuations in neural activity. We then train a linear readout in simulated networks to produce the muscle activation patterns observed during locomotion. This allows us to test whether the predicted changes carry over to EMG variability, and whether they can quantitatively reproduce the experimental age effect. Because the model allows us to manipulate circuit parameters directly, this approach goes beyond correlation and lets us establish which age-related changes in spinal circuit properties are sufficient to increase motor variability.

## 2 Methods

### 2.1 Experiments

#### 2.1.1 Experimental Datasets

We included two publicly available walking datasets containing electromyography (EMG) and gait events from both younger and older adults. The first is a treadmill walking dataset by Santuz et al. (2020, 2022) that contains data from two distinct groups of younger (*n*=19, 12 female, 27.2±3.4 years) and older (*n*=19, 14 female, 72.3 ± 4.5 years) participants, with recordings of 13 muscles of the right leg. Two one-minute EMG recordings were acquired at a fixed speed of 1.2 m/s for younger participants and 1.1 m/s for older participants.

The second is an overground walking dataset by Van Criekinge et al. (2023a, 2023b), which includes 138 participants (73 female, 51 ± 20 years) over a continuous age range of 21 to 86 years, with bilateral recordings of 7 leg muscles. Participants walked at self-selected speed along a walkway with embedded force plates. The experimenters aimed to record at least six steady-state walking trials, with at least three clean heel strikes of each foot on the force plates.

The experimental protocols and data acquisition are summarised in Appendix A.

#### 2.1.2 EMG Preprocessing

EMG signals were processed in three steps: artefact detection, filtering to obtain the linear envelope, and artefact removal. First, movement and electrode-contact artefacts were identified in the raw EMG signal. These manifested differently in the two datasets and were therefore handled separately. In the overground database, artefacts appeared as signal saturation, identified as sections in which the raw EMG amplitude exceeded 1.249 V for at least three consecutive samples. In the treadmill database, artefacts did not saturate the signal; cycles were instead flagged as outliers when the peak amplitude of the raw signal exceeded the subject- and muscle-specific median by more than k=10 times the median absolute deviation. This threshold was deliberately set well above the conventional default used for outlier detection (Leys et al., 2013) to avoid removing genuine high-variability cycles rather than artefacts, and its adequacy was confirmed by visual inspection of flagged and non-flagged cycles.

Then, for both datasets, the raw EMG signals were band-pass filtered between 10 and 450 Hz using a zero-phase fourth-order Butterworth filter. Signals were subsequently full-wave rectified and low-pass filtered at 10 Hz (2nd order Butterworth, zero-phase) to obtain the linear envelope.

The identified artefacts were removed after filtering. In the treadmill dataset, any cycle that contained a muscle with an artefact was fully excluded. In the overground dataset, where data was scarce, a more conservative approach was taken, and only the saturated region, extended by 50 samples (50 ms) on either side, was removed from the linear envelope.

#### 2.1.3 Data Selection and Normalisation

Each EMG envelope was segmented into strides from heel strike to the subsequent ipsilateral heel strike. Each stride was time-normalised by resampling to 201 equally spaced samples using linear interpolation, so that the first and last samples both correspond to heel strike (0% and 100% of the gait cycle). Strides and participants were then selected based on the quality of the heel-strike events and the amount of available EMG data. In the treadmill dataset, visual inspection of stride durations revealed that some events were incorrectly detected, with an implausibly short stride followed by an implausibly long stride (or vice versa). This led to the exclusion of 15 strides from 3 participants, yielding an average of 118.1 ± 10.0 strides per participant for the 38 included subjects.

In the overground dataset, recordings of one or more muscles were missing for numerous participants, and the number of strides per leg varied considerably. We analysed the left and right legs separately and included a leg only if all muscles were recorded and if, after artefact removal, at least two valid strides were available at each point of the gait cycle for each muscle. If both legs satisfied this, the outcome measures were then averaged across the two legs. If a single leg satisfied this, this was taken as the participant’s outcome measure. Otherwise, the participant was excluded. This resulted in 82 included participants (44 female, 55.3 ± 17.9 years), with an average of 6.4 ± 2.0 strides per included leg.

No maximal voluntary contraction data were available in either dataset. Therefore, each muscle’s envelope was amplitude-normalised to the peak of its own average cycle. The average normalised cycles were also used as target signals for the simulated networks.

### 2.2 Modelling

#### 2.2.1 Overview

To evaluate the impact of central changes on muscle variability, we modelled the spinal pattern formation using a reservoir network (as described in De Graaf et al., 2025) trained to reproduce the EMG patterns observed during locomotion. This network receives an external input 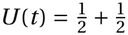 sin(*ωt*) which entrains the spinal network to the locomotor frequency *ω*/2*π*. Conceptually, this input represents a lump sum of all the time-varying inputs received by the spinal pattern formation network during locomotion, including input from the spinal rhythm generator, sensory feedback and supraspinal (e.g. cortical) inputs.

We varied the strength of the external input’s weights and the strength of the recurrent connectivity. The influence of these parameters on the network dynamics and output variability was assessed using a combination of dynamical mean-field theory and simulations of networks trained to reproduce the muscle patterns observed in treadmill walking.

#### 2.2.2 Recurrent Neural Network

We considered networks with balanced excitatory and inhibitory synaptic weights at the network level (see Appendix B for a theoretical extension to unbalanced networks) with *N* /2 = 500 excitatory and *N* /2 = 500 inhibitory neurons. The network has one output *Ŷ*_*m*_ per muscle *m* = 1…*M*. Each output is a linear readout of the neural firing rates *φ*(*x*_*j*_ (*t*)), with *x*_*j*_ (*t*) the pre-activation of neuron *j*. We use a nonnegative activation function, namely, a rectified hyperbolic tangent *φ*(*x*) = max(0, tanh(*x*)). The outputs read:

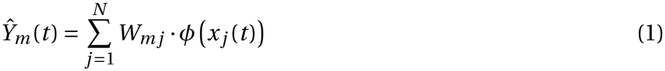

The neuron activation evolves according to:

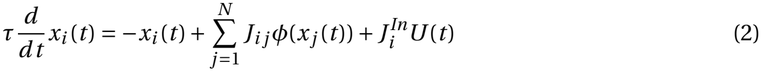

with *τ* the neural time constant, 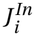 the input weights, and *J*_*i j*_ the recurrent weights consisting of both excitatory and inhibitory weights. The input weights are drawn from a Gaussian distribution with mean 0 and variance 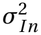. The recurrent weights are sparse (connection probability *p* = 0.1), with non-zero weights given by the absolute values of samples drawn from a Gaussian distribution with zero mean, positive for excitatory and negative for inhibitory connections. The variance of the distribution is chosen such that the total variance of synaptic strengths is *G*^2^/*N*, where *G* represents the overall recurrent connectivity strength.

#### 2.2.3 Dynamical Mean-Field Theory

To characterise network activity analytically, we used dynamical mean-field theory. DMFT reduces the network interactions down to one representative neuron by replacing the recurrent input to each neuron by a Gaussian process, which becomes exact in the large network limit. The mean and variance of this input are then determined self-consistently by the mean and variance of the neuron firing rates across the network. We simplified the analysis by considering that the external input is slow, such that at any point in the oscillatory cycle the input is effectively constant with amplitude *U*_*C*_, and the network activity reaches a stationary state. We analysed the activity in the resulting stationary state for an effective input amplitude *U*_*C*_ that best captures the influence of the simulation input *U* (*t*); the choice of which is described below. The derivation of the mean-field equations can be found in Appendix B.

For balanced networks, the mean input to the neurons is zero. The variance of the inputs across the population can be decomposed into two contributions: a static heterogeneous term Δ_*h*_, which corresponds to the variance across neurons of their baseline input, and the variance of the temporal fluctuations Δ_0_ around these constant baselines. Only the temporal fluctuations can give rise to inter-stride variability. An analogous decomposition can be applied to the firing rates. These networks can exhibit two dynamical regimes, depending on the network parameters. They either have a stable fixed point, to which the activity converges, such that there are no temporal fluctuations (Δ_0_ = 0). Alternatively, they generate chaotic activity, such that neural activity fluctuates in time (Δ_0_ > 0). In this chaotic regime, we used the variance of the temporal fluctuations in the firing rates (calculated using DMFT for a constant input *U*_*C*_) as an approximation for inter-stride variability in firing rates of simulated networks driven by a time-varying input *U* (*t*). The effective constant input *U*_*C*_ is chosen such that the total power of the signal over a cycle is the same as in the simulation, i.e., 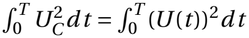, thus 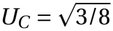.

#### 2.2.4 Training

For each tested parameter combination of input strength *σ*_*In*_ and recurrent strength *G*, we generated 12 networks per participant with different random seeds (resulting in 456 unique networks per parameter combination). A preliminary analysis showed that averaging over 12 seeds is sufficient to achieve a standard error of less than 5% on the resulting muscle variability. Each network was trained to reproduce the mean muscle activations of a single participant from the treadmill dataset. To construct each participant’s training signal, we averaged the EMG profile of each of the 13 muscles over all included strides, upsampled to 1001 samples, and normalised it to its maximum over the gait cycle. This yielded a 13-dimensional signal spanning one gait cycle, in which the activity of each muscle ranged between zero and one. The training signal consisted of 12 repetitions of this gait cycle. The networks were simulated by Euler-forward integration of equation (2) for each time step, using a neural time constant *τ* equal to ten samples. The input thus varied a hundred times slower than the neural time constant (biologically, this could correspond to *τ* = 10*ms* and a gait cycle lasting 1 second).

Each network was then trained using the recursive least squares (RLS) algorithm described by Haykin (2014) and implemented in the FORCE learning framework of Sussillo and Abbott (2009). During training, only the output weight matrix **W**(*t*) was optimised, while the recurrent and input connections remained fixed. In the original formulation, the network output is fed back to the network through feedback weights. In our simulations, these feedback weights were set to zero. Training therefore changes only how network activity is read out, not the network dynamics. Trained and untrained networks thus have identical neural activity, and inter-stride variability in the output arises entirely from the intrinsic fluctuations in the reservoir.

The output weights were updated online according to

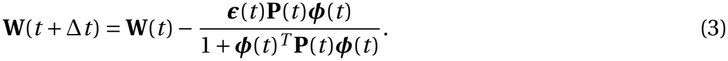

Here, *ϵ* is the output error (***Ŷ*** (*t*) − ***Y*** (*t*), with ***Y*** the target output) and ***P*** (*t*) denotes the RLS learning-rate matrix, representing an estimate of the inverse correlation matrix of the neuronal activations with regularisation (Sussillo & Abbott, 2009). It was initialised as ***P*** (0) = *δ*^−1^ ***I***, where *δ* is the regularisation parameter and ***I*** is the [*N* × *N*] identity matrix. The learning-rate matrix was updated according to

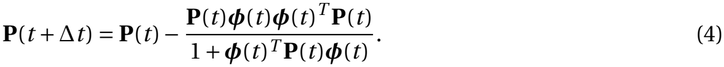

At the start of training, output weights were initialised at zero. Each network underwent 5 training iterations. After training, networks were tested on their ability to reproduce a testing signal consisting of 22 repetitions of the gait cycle, with the first two cycles ignored to remove transients.

### 2.3 Outcome measures

#### 2.3.1 Overall Inter-stride Variability

For the experimental data, we calculated the inter-stride sample variance at each time point of the time-normalised cycles and averaged this over the gait cycle to yield an M-dimensional vector of muscle variability per participant. Finally, we averaged this across muscles, yielding a single value of overall variability per participant.

For the simulations, we applied the same analysis to the output of the trained networks: We calculated the inter-stride sample variance across the 20 test cycles at each time point and averaged it over the gait cycle. This yielded an M-dimensional vector of muscle variability. Averaging across muscles returns a single value of inter-stride variability for each of the 456 subject × network combinations. We applied the same procedure to the neural firing rates, averaging the variance across neurons instead of muscles, to obtain a value of overall neural variability for all 456 networks. Note that, since half the networks were trained on the muscle profiles of younger participants and the other half on those of older participants, differences in variability between parameter values cannot be attributed to differences in muscle profiles between younger and older participants.

#### 2.3.2 Parameter Selection for Neural Networks

We asked which parameter change could account for the increase in inter-stride variability observed experimentally between the old and young groups. To answer this, we first fixed a reference point for the young condition, at *G* = 3, *σ*_*In*_ = 1. This point lies in the chaotic regime, as determined by dynamical mean-field theory (see Appendix B). This is required for the model to produce any inter-stride variability, as, below the transition, the network activity does not vary across cycles. We then used a bisection method to find the parameter values that recreate the experimental difference between younger and older adults, quantified using the two-sample Hodges-Lehmann estimator. This was done separately for the two parameters, yielding two reference points for the old group: one with a different recurrent strength, referred to as ‘Old *G*’, and one with a different external input strength, referred to as ‘Old *σ*_*In*_ ‘. Additionally, we simulated the networks along a range of values spanning the old-young difference, i.e., we simulated networks with fixed *σ*_*In*_ = 1 and varying *G* ranging from 2.8 to 3.8 in steps of 0.1, and networks with fixed *G* = 3 and *σ*_*In*_ ranging from 0.45 to 1.1 in steps of 0.05.

#### 2.3.3 Across-Muscle Variability

To determine the structure of inter-individual differences in EMG variability, we applied principal component analysis to the set of M-dimensional vectors of muscle variability and extracted the 1st principal component. We applied this analysis separately for the treadmill (13 muscles and 38 participants) and overground (7 muscles and 82 participants) datasets. For the simulations, we applied the same analysis to the muscle variability vectors of all simulated networks. We pooled across all parameter values along each sweep: varying *G* with *σ*_*In*_ = 1 (456 networks for each of the eleven parameter combinations), and separately varying *σ*_*In*_ at *G* = 3 (456 networks for each of the fourteen parameter combinations).

Even for uncorrelated muscles, the first principal component (PC1) explains more than 1/*M* of the variance in a finite sample. To correct for this, we built a null distribution by randomly permuting each muscle’s values independently across observations (1000 permutations). This preserves the distribution of each muscle’s variability but removes correlations between muscles. We then quantified the shared variability as the excess variance explained by PC1: the variance explained by the observed PC1 minus the mean variance explained by PC1 of the permuted datasets. We checked that none of the permuted datasets yielded a PC1 explaining as much variance as the observed PC1.

### 2.4 Statistical Analysis

Statistical analyses were performed in MATLAB R2025b with the significance level set at *α* = 0.05. Variability measures are bounded at zero and typically right-skewed, so non-parametric methods were chosen a priori and used throughout. Data are reported as median [25th–75th percentile].

The effect of age on inter-stride variance in the experimental datasets was assessed using Theil–Sen regression, with age (in years) as the predictor (custom implementation). The slope *b* is reported per decade (i.e., the year-slope multiplied by 10) with its 95% confidence interval (obtained via Sen’s method (Sen, 1968)). Kendall’s *τ* (`corr`) was used to assess the strength and significance of the age effect.

In the treadmill dataset, younger and older adults were compared using the two-tailed Mann–Whitney *U*-test (via `ranksum`), with the rank-biserial correlation *r*_*rb*_ as effect size and bootstrap 95% confidence intervals (1000 resamples). For the simulated data, the three conditions (Young, Old *G* and Old *σ*_*In*_) were first compared with a Kruskal-Wallis test (`kruskalwallis`). Post-hoc pairwise comparisons were subsequently performed using a two-tailed Mann–Whitney *U*-test with *r*_*rb*_ and bootstrap 95% confidence intervals (1000 resamples), and with the *p*-values corrected for the three comparisons using the

Holm–Bonferroni method.

## 3 Results

### 3.1 Overall EMG Variability Increases with Age

To test whether the age-related increase in locomotor variability is also observed at the muscular level, we compared overall EMG variability between younger and older adults in two experimental datasets. In the treadmill dataset, the overall variability, averaged across 13 recorded muscles, was higher in the group of older adults (0.0265 [0.0231–0.0298], *n* = 19) compared to the younger adults (0.0173 [0.0155– 0.0263], *U* = 110, *z* = −2.04, *p* = 0.041, *r*_rb_ = −0.39, 95% CI [−0.68, 0.00]; blue vs orange in Figure 1a,b).

**Figure 1.**
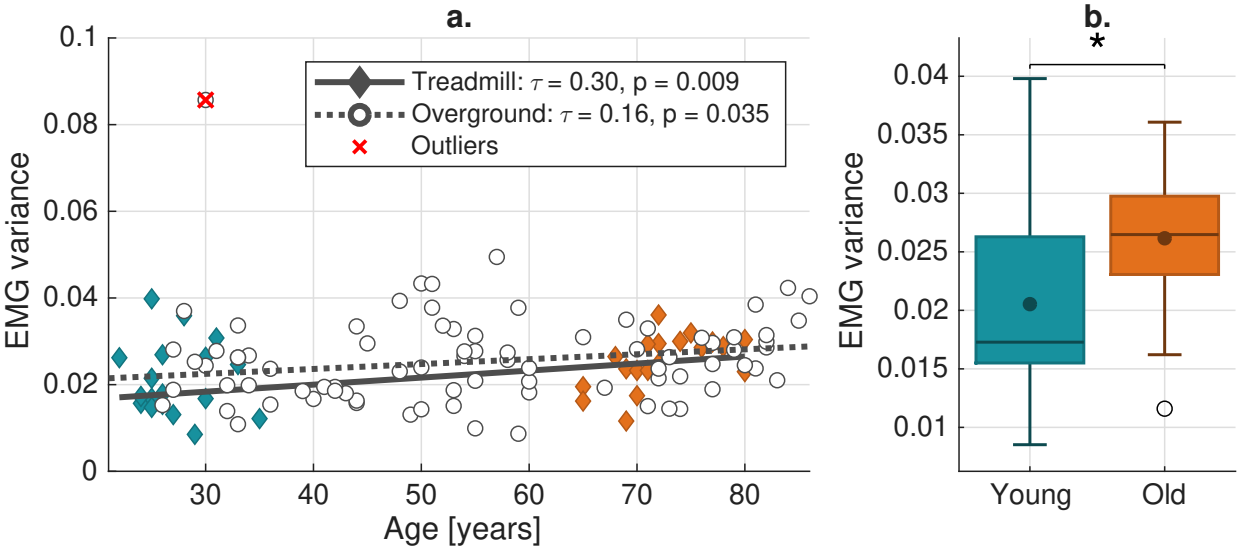
EMG variability increases with age. **(a)** Inter-stride EMG variance (averaged over the gait cycle and across muscles) as a function of age. Coloured diamonds show individual participants from the treadmill dataset (blue: younger; orange: older), and open circles show participants from the overground dataset. Solid and dotted lines indicate Theil–Sen fits for the treadmill and overground datasets, respectively. **(b)**. Boxplots of the per-subject inter-stride EMG variance for the younger and older treadmill groups. Boxes show the interquartile range, horizontal lines mark medians, whiskers extend to the most extreme values within 1.5× IQR. The dot in each boxplot shows the one-sample Hodges–Lehmann estimator for that group. Asterisks indicate significant pairwise differences (two-tailed Mann–Whitney U-test; *p < 0.05, **p < 0.01, ***p < 0.001).

The difference was estimated to be 0.00577 using the two-sample Hodges-Lehmann estimator. The regression showed a significant increase in the EMG variance with age (*b* = 1.62 × 10^−3^ per decade, 95% CI [0.50, 2.63] ×10^−3^, *τ* = 0.30, *p* = 0.009, *n* = 38; solid line in Figure 1a).

In the overground dataset, the overall variability, averaged across 7 muscles, showed a non-significant increase with age (*b* = 1.01×10^−3^ per decade, 95% CI [−0.12, 2.16] ×10^−3^, *τ* = 0.14, *p* = 0.073, *n* = 82; Figure 1a, circles and dotted line). This was mainly caused by a large outlier among the young participants. Removing this outlier yielded a significant increase with age (*b* = 1.13 × 10^−3^ per decade, 95% CI [0.09, 2.29] ×10^−3^, *τ* = 0.16, *p* = 0.035, *n* = 81). The weaker effect in the overground data may partly reflect the much smaller number of cycles available per participant, which makes each participant’s estimate noisier (6.4 ± 2.0 cycles per leg vs 118.1 ± 10.0 on the treadmill). Ageing thus seems to be associated with a moderate increase in overall muscle variability during walking.

### 3.2 Theory: Recurrent and Input Strength Control Internally Generated Variability

To identify which central changes could increase inter-stride variability, we first characterised the dynamics of the spinal pattern formation network analytically using dynamical mean-field theory (DMFT; Appendix B). Consistent with previous work (Rajan et al., 2010; Sompolinsky et al., 1988), the DMFT analysis predicted that networks are stable, converging to a fixed point without temporal fluctuations, below a critical value of the recurrent strength *G*, and chaotic above it (Figure 2, black curve). The critical value of *G* increased with increasing input strength *σ*_*In*_, indicating that the external input has a stabilising effect.

**Figure 2.**
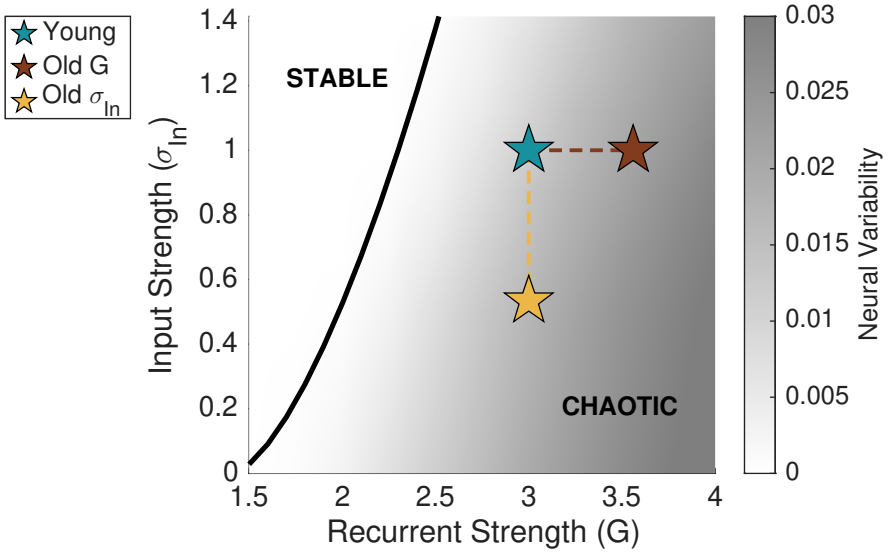
Effect of recurrent and input strength on variability, derived from DMFT. Phase diagram from dynamical mean-field theory as a function of recurrent strength G and input strength σ_In_. The black curve separates the stable regime (fixed point, no temporal fluctuations) from the chaotic regime. Shading indicates the predicted neural variability, quantified as the temporal variance of firing rates. The blue star marks the young reference point (G = 3, σ_In_ = 1). Lines show the two parameter changes considered: increasing G and decreasing σ_In_.

Only temporal fluctuations of the neural activity can give rise to inter-stride variability. We therefore placed the reference point for the young condition inside the chaotic regime (*G* = 3, *σ*_*In*_ = 1; Figure 2, blue star) to ensure inter-stride variability. From this point, we considered two candidate age-related changes: an increase in recurrent strength and a decrease in input strength (Figure 2, dashed lines). Along both directions, DMFT predicted that overall neural variability increases with recurrent strength *G* (Figure 3a, dashed black line) and decreases with input strength *σ*_*In*_ (Figure 3b, dashed black line). Simulations of finite networks confirmed these trends (Figure 3a,b, solid lines and shading; see Figure S.1 in Appendix C for the full parameter space). DMFT slightly overestimated the simulated variance, as may be expected from the constant-input approximation and finite network size.

**Figure 3.**
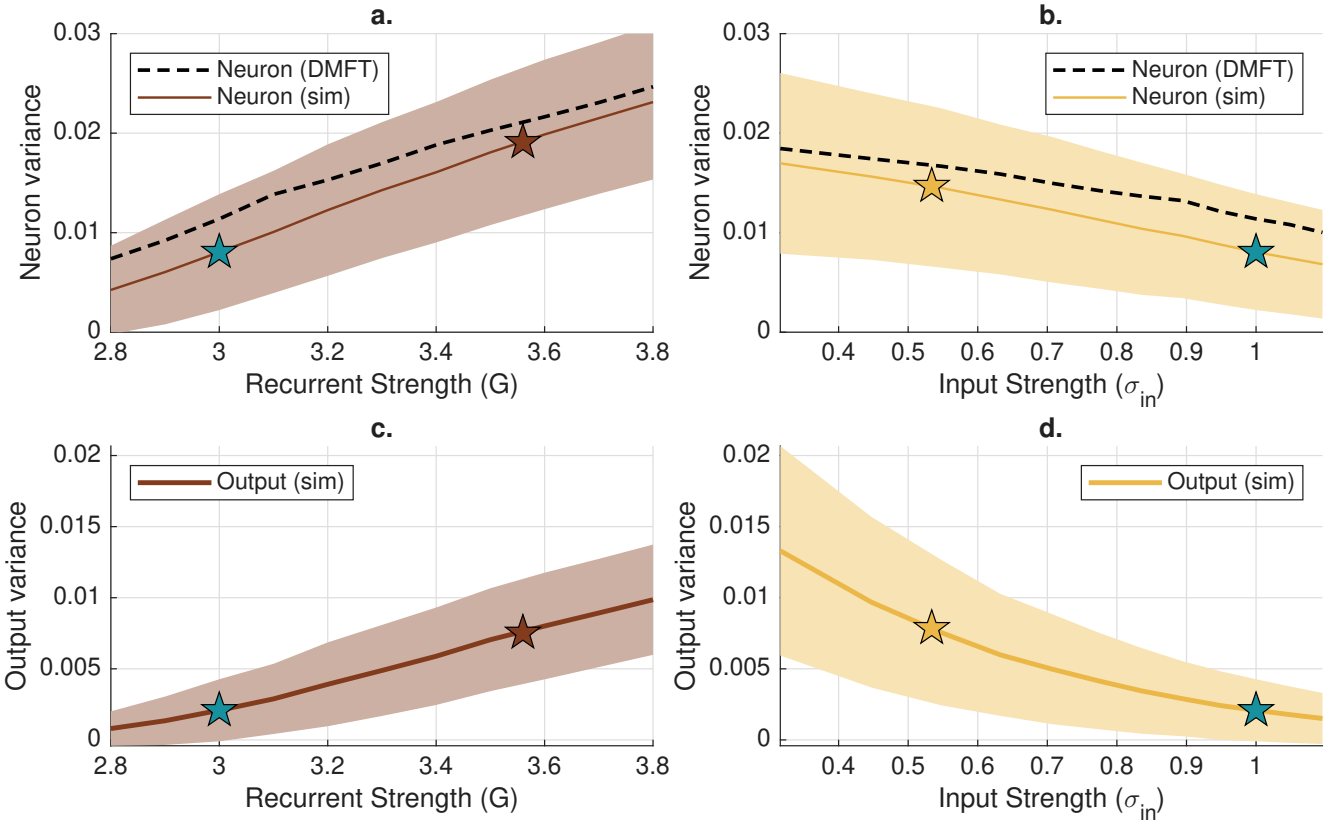
Variance increases with increasing recurrent strength or decreasing external input strength. (**a,b**). Neural variance as a function of recurrent strength G at σ_In_ = 1 (a) and of input strength σ_In_ at G = 3 (b). **(c,d)** Variance of the simulated EMG (network output) as a function of recurrent strength G at σ_In_ = 1 (c) and of input strength σ_In_ at G = 3 (d). Solid lines and shading show mean ± SD across all 456 simulated networks for each parameter setting. Dashed lines indicate the DMFT predictions. Stars mark the young reference point (blue) and the parameter values reproducing the experimental age difference: Old G (G = 3.563, brown) and Old σ_In_ (σ_In_ = 0.534, yellow).

### 3.3 Simulated Muscle Variability Follows Neural Variability and Can Account for the Age Effect

We next trained a linear readout of each network to reproduce the treadmill EMG patterns of individual participants. The trained networks reproduced the participants’ mean EMG profiles with sufficient accuracy across all parameter settings (mean *R*^2^ between 0.64 and 0.98; see Figure S.2 in Appendix C), so the variability did not come at the expense of the mean activation pattern. Starting from the young reference point (blue stars in Figure 3 and box in Figure 4a), the experimental increase of 0.00577 in the variability with age could be reproduced by increasing *G* to 3.563 (brown stars and box) or by decreasing *σ*_*In*_ to 0.534 (yellow stars and box).

**Figure 4.**
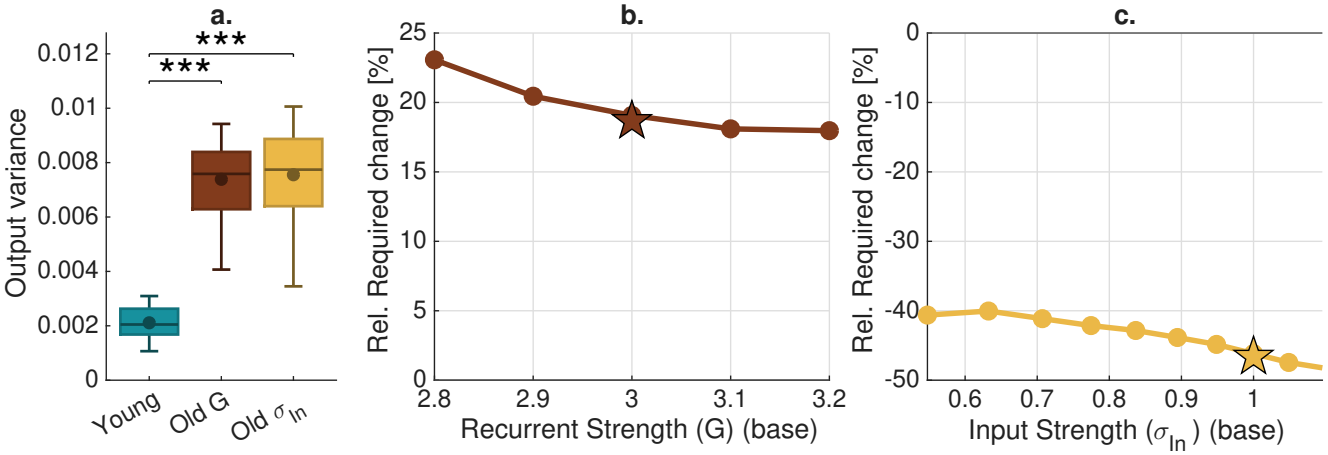
Changes in recurrent or input strength can reproduce the age-related increase in EMG variability. **(a)**. Boxplots of the simulated inter-stride variance for the Young condition and for the two simulated old conditions, Old G (brown) and Old σ_In_ (yellow), analogous to the experimental boxplots in Figure 1b. The simulated old conditions were matched to the experimental age difference by construction. Asterisks indicate significant pairwise differences (two-tailed Mann–Whitney U-test, Holm–Bonferroni corrected; *p < 0.05, **p < 0.01, ***p < 0.001). **(b,c)** Required relative change in recurrent strength G (b) or input strength σ_In_ (c) to reproduce the experimental age difference, as a function of the starting (young) value. Stars mark the reference point used in (a).

The relative change required depends on the starting point (Figure 4b,c). For *G*, the required change becomes smaller further into the chaotic regime (i.e. at higher *G*), whereas for *σ*_*In*_ the effect is reversed.

These results indicate that possible age-related alterations in spinal circuitry, namely an increase in recurrent coupling or a decrease in descending/sensory input, can quantitatively account for the experimentally observed increase in EMG variability.

### 3.4 Increased Variability Is Shared Across All Muscles

The centrally driven increase in variability in our simulations is due to an increase in neural fluctuations. Networks with larger neural fluctuations are predicted to have higher variability across muscles. To test this, we performed a principal component analysis on the inter-stride variability of the network outputs. When varying either *G* or *σ*_*In*_, the first principal component (PC1) had positive and nearly uniform loadings across all muscles (Figure 5a) and explained 74.0 and 78.2 percentage points more variance than expected by chance, respectively (82.4% and 86.5% in total). Both parameter changes thus increased the variability of all muscles together.

**Figure 5.**
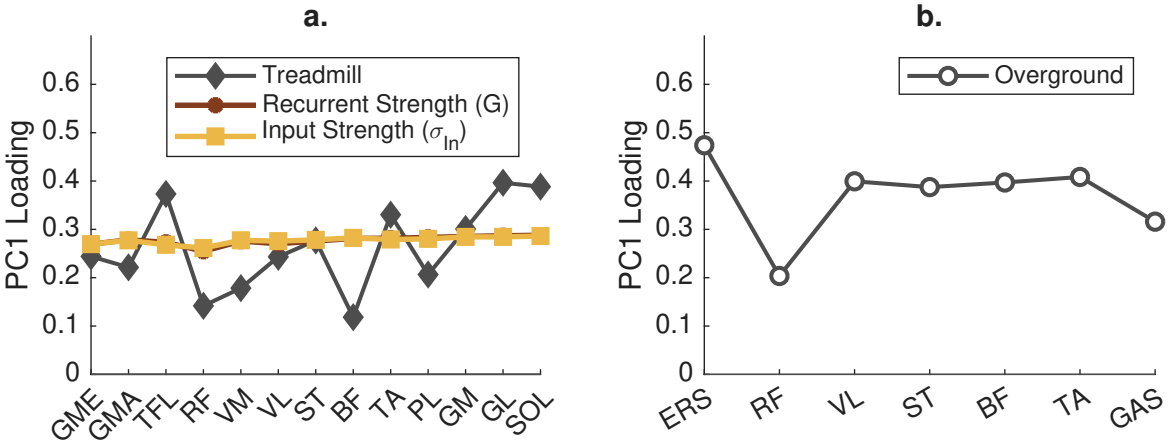
Variability is shared across muscles in simulations and experiments. **(a)**. Loadings of the first principal component (PC1) of inter-stride muscle variability for the treadmill dataset (diamonds) and for simulated networks pooled across the sweep in recurrent strength G (brown) or input strength σ_In_ (yellow). **(b)** PC1 loadings for the overground dataset. Muscle abbreviations: ERS, erector spinae; GME, gluteus medius; GMA, gluteus maximus; TFL, tensor fasciae latae; RF, rectus femoris; VM, vastus medialis; VL, vastus lateralis; ST, semitendinosus; BF, biceps femoris; TA, tibialis anterior; PL, peroneus longus; GM, gastrocnemius medialis; GL, gastrocnemius lateralis; GAS, gastrocnemius; SOL, soleus.

We then tested whether a similar shared component was present in the experimental data. In both the treadmill and overground datasets, PC1 likewise had positive loadings for all muscles (Figure 5), and explained 12.4 and 20.8 percentage points more variance than expected by chance, respectively (28.7% and 41.4% in total). Participants thus tended to have either larger-than-average variability in all muscles, or lower-than-average variability in all muscles, consistent with our simulations of a centrally driven change in variability.

## 4 Discussion

We asked whether the increase in kinematic and kinetic variability documented during locomotion with age is already present at the level of muscle activation, and whether age-related changes in spinal circuitry could account for it. We found a robust increase in EMG fluctuations with age in treadmill walking. For overground walking, this effect was only present after removing an outlier. Using neural network models, we explored two central sources of variability: an increase in the recurrent connection strength in spinal pattern formation networks and a decrease in the strength of the external input they receive. Theoretical analyses and simulations showed that both changes led to an increase in the inter-stride EMG variability, reproducing the experimentally observed difference between younger and older participants. The simulations further predict that central sources of variability increase the variance across muscles, a phenomenon that was indeed reflected in the experimental data. Our results thus indicate that central changes can account for the increase in inter-stride variability in older adults.

### Shared Age Effect Across Muscles

Previous studies investigating inter-stride EMG variability reported age-related increases in some, but not all, muscles and the affected muscles differed between studies. During treadmill walking at matched speeds, variability was higher in older adults only in the biceps femoris and tibialis anterior, but not in the vastus lateralis and gastrocnemius (Kang & Dingwell, 2009). During overground walking, age-related increases were mainly observed in the rectus femoris and only in specific gait phases, but not over the full cycle (Bailey et al., 2019). These studies differed in walking mode, speed control, and the variability metric, which together may partly explain the inconsistent findings. A small age effect common to many muscles could explain why studies with smaller samples that tested muscles individually might find varying results.

### Treadmill vs. Overground Walking

While we found significant age effects in both overground and treadmill walking, the fit for overground walking was not as strong, and depended on the removal of an outlier. Part of this difference is likely due to methodological differences between the two datasets. Overground variability was estimated from about six strides per leg, which makes each estimate much less precise than the treadmill estimates based on about 120 strides. In addition, these strides came from separate walkway passages, which may have been crossed at slightly different speeds, adding variance that may be unrelated to stride-to-stride fluctuations in continuous walking. The difference may, however, also reflect genuine differences between treadmill and overground walking. Treadmill walking reduces inter-stride variability compared with overground walking (Dingwell et al., 2001; Hollman et al., 2016; Schmitt et al., 2021) and constrains muscle activation patterns (Mileti et al., 2020). This lower background variability may make age-related differences easier to detect. Consistent with this, older adults showed higher gait variability than younger adults on a treadmill but not overground in Moreno Jaramillo et al. (2026). Furthermore, differences in muscle variability between people with chronic ankle instability and controls are more frequently reported for treadmill than for overground walking (Labanca et al., 2021). Long, continuous overground recordings are needed to establish more clearly whether inter-stride EMG variability is indeed consistently higher in older adults during everyday overground walking.

### Central Changes Can Account for the Age-Related Increase in EMG Variability

Age-related changes in spinal circuitry could contribute to the greater EMG variability seen in older adults. In our model, either an increase in recurrent strength or a decrease in input strength reproduced the experimentally observed age difference quantitatively, with the networks still reproducing participants’ mean activation patterns. The model also predicts that centrally generated variability should increase in all muscles together, as shown by the nearly uniform loadings across muscles in the first principal component of the inter-stride variability. This is consistent with the assumption that age-related changes affect the spinal locomotor circuitry globally, so that CPGs distribute their increased fluctuations to every muscle. In line with this prediction, both experimental datasets had all positive muscle loadings in PC1, indicating that participants with high variability in one muscle indeed tended to have high variability in all muscles. This shared component was much weaker in the experiments than in the simulations, suggesting that a large part of the measured variability is specific to individual muscles. This is expected, because the model was built to simulate only central variability and does not include the peripheral and measurement-related sources that also contribute to recorded EMG. Together, these findings thus suggest that changes in spinal network properties could explain part of the higher variability in older adults, and that this central contribution may be recognised through its shared expression across muscles.

Because stronger recurrent connectivity and weaker input produce the same increase in variability and the same structure across muscles, the simulations alone cannot tell them apart, but physiological evidence points towards a loss of input. Older adults show reduced corticomuscular coherence (Roeder et al., 2020; Sato & Choi, 2022; Spedden et al., 2019) and weaker common input (Guo et al., 2024), and spinal reflex excitability decreases (Geertsen et al., 2017), indicating a reduced strength of cortical and peripheral inputs. In contrast, we are not aware of any evidence that spinal connection strengths become stronger with age. If ageing changes intraspinal connectivity at all, the available evidence suggests that it becomes weaker. For example, aged rodents and monkeys lose synapses in the spinal cord with age (Castro et al., 2023; Kullberg et al., 1998; Maxwell et al., 2018). Because the two parameters act in opposite directions, such a loss would partly offset the destabilising effect of reduced input, which may explain why some older participants show variability comparable to that of younger participants. We thus consider a loss of input the more likely central contributor to the increase in EMG variability with age, possibly partly offset by weaker intraspinal connectivity.

A remaining question is whether the loss of input required to reproduce the age effect is physiologically plausible. In the model, the age effect corresponded to a reduction in the typical input weight of about 47% (*σ*_*In*_ from 1 to 0.534). This is a substantial reduction, but should be treated as an upper bound, because it assumes that non-central sources of variability do not change with age. In addition, the required change depends on the network’s operating point, which is unknown; however, across the range we tested, the required reduction varied only between 40 and 50%. The model therefore cannot specify how much input is lost with age, but it shows that a reduction of this order, reflecting the combined decline of descending and sensory input, is sufficient to account for the observed increase in EMG variability.

In our model, the stabilising effect of the input does not depend on its timing within the gait cycle. In the simulations above, the age effect was reproduced by decreasing the strength of the input weights, thereby scaling the whole sinusoidal input, and resulting in an old-young difference that fluctuates over the cycle. However, a constant change in the input, achieved by shifting the midline of the sinusoid, reproduces the experimental old-young difference equally well (see Appendix C, Figure S.3). This indicates that our results generalise to a general loss of input, and, moreover, that a loss of rhythmic input can be compensated by a constant increase in input. This may explain why constant vibration of the foot sole can reduce variability in both elderly fallers and non-fallers (Galica et al., 2009), even when the stimulation is not timed to the movement. The stabilising effect of the input thus depends mainly on its overall strength rather than its timing, which broadens the range of age-related and clinical changes our model could account for.

### Beyond Healthy Ageing

Locomotor variability changes across the whole lifespan: it decreases from childhood to adulthood (Granata et al., 2005; Hausdorff et al., 1999), and increases again in older age (Hausdorff et al., 2001; Kang & Dingwell, 2008; Kowalski et al., 2022). Our model provides a possible explanation for both transitions. During development, synaptic pruning (Eyre et al., 2001; Huttenlocher & Dabholkar, 1997) would reduce the recurrent strength *G*, while the maturation of the descending drive (Koh & Eyre, 1988; Petersen et al., 2010) would increase *σ*_*In*_. Both changes stabilise the network. During ageing, the discussed loss of input would then destabilise it again. This account remains a hypothesis, but it can be tested by applying the present analysis to EMG recordings from children.

Similarly, our model may help explain the increase in variability observed in numerous neurological disorders that reduce descending input, such as stroke (Balasubramanian et al., 2009; Wang et al., 2020) and (incomplete) spinal cord injury (Awai & Curt, 2014; Sohn et al., 2018), or sensory input such as vestibular disorders (McCrum et al., 2019; Zhu et al., 2026) and sensory peripheral neuropathies (Wuehr et al., 2014). In line with this, the stroke participants in the overground dataset, who were excluded from the main analysis, showed higher EMG variability than the similarly aged controls (see Figure 6). These patient groups could offer a direct test of whether a loss of input increases EMG variability across muscles.

**Figure 6.**
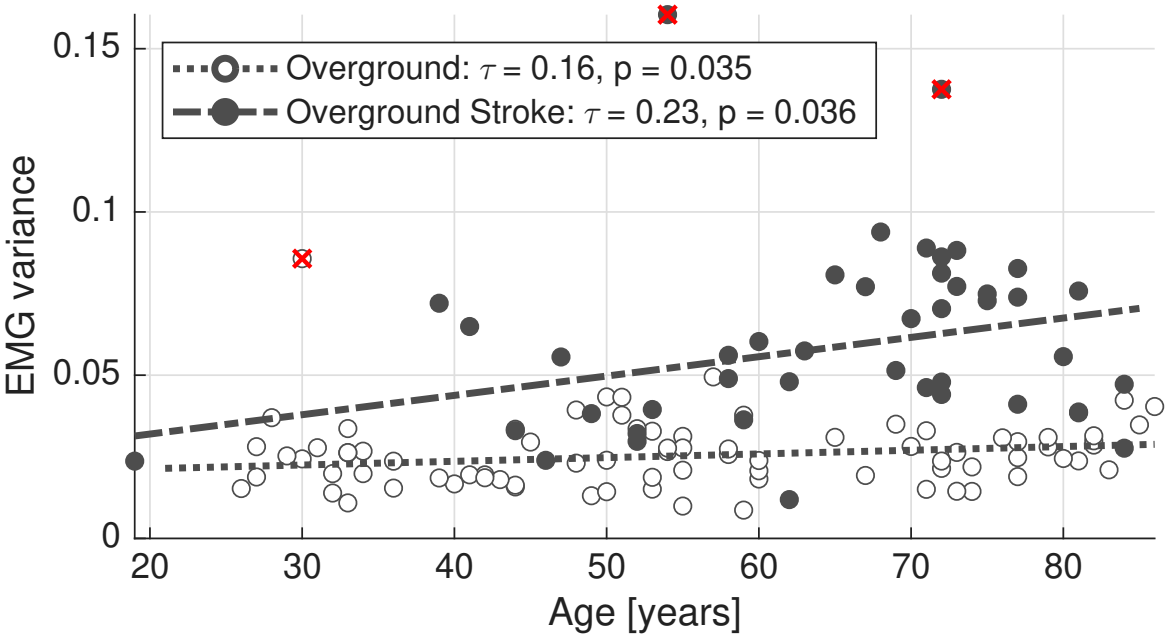
EMG variability increases with age and is higher in people with stroke. Inter-stride EMG variance (averaged over the gait cycle and across muscles) as a function of age for subjects from the overground dataset with (filled circles) and without stroke (open circles). Red crosses indicate outliers that have been removed (quartile method) from the statistical analysis. Regression lines indicate Theil–Sen fits for the able-bodied (dotted) and stroke (dashed-dotted) subjects in the overground dataset.

### Limitations and Future Directions

Our experimental findings rest on two existing datasets that differed in protocol, recorded muscles and EMG system, and neither included maximal voluntary contractions. We therefore normalised each muscle to the peak of its average cycle. Moreover, both datasets included relatively healthy older adults: the treadmill participants were regularly active, and the overground participants were screened for neurological, orthopaedic and visual impairments. As older adults at risk of falling show higher gait variability than their non-falling peers (Hausdorff et al., 2001), including in EMG (Park & Bae, 2024), the age effect in the wider older population is likely larger than observed here. Including frail or fall-prone older adults, and following individuals longitudinally, could reveal a larger effect.

On the modelling side, we chose a deliberately minimalistic model: the rhythm generator, supraspinal input and sensory feedback are lumped into a single external input that is identical in every cycle, the connectivity is random, and the model contains no musculoskeletal dynamics. This allowed us to isolate the variability that results directly from changes in recurrent and input strength, but leaves out processes that may affect variability during real walking. Note that the experimental EMG variance is indeed much higher than the simulated output variance (see Figure 1b vs. Figure 4a). This difference can be explained by other sources of variability not accounted for in our model, such as peripheral influences or measurement noise. If non-central sources of variability also increase with age, the required parameter changes are overestimated and they should thus be viewed as upper bounds. Additionally, because the input is fixed, the model cannot capture how fluctuations in muscle activity alter the movement and thereby the sensory feedback the network receives. Such closed-loop feedback could dampen variability, if it corrects deviations and acts as an additional stabilising input, but it could also amplify variability, by adding sensory noise to the input the network receives. Similarly, spinal locomotor circuits have a specific structure, such as reciprocal inhibition between flexor and extensor networks (Kiehn, 2016). Extending the model with closed-loop feedback and structured connectivity would test whether the effects of recurrent and input strength generalise.

Finally, the shared structure across muscles supports, but does not establish, a central origin, as factors that affect all of a person’s muscles, such as skin–electrode impedance, subcutaneous tissue or walking speed, could produce a similar pattern. Our results thus show that central changes can account for the age-related increase in EMG variability, not that they do. Whether they do could be tested by manipulating the input to the spinal cord while recording EMG from multiple muscles over many strides, for instance through sensory stimulation such as vibrating insoles (Galica et al., 2009; Khaliliyan et al., 2026), or with transcutaneous spinal cord stimulation (Clark et al., 2022). Since a constant input stabilised the network as effectively as a rhythmic one, such stimulation need not be timed to the gait cycle. The model predicts that it would reduce variability in all muscles together, whereas we expect that peripheral changes are more likely to affect specific muscles.

## Conclusion

Inter-stride EMG variability during walking is higher in older adults, and this increase is largely shared across muscles. Using a recurrent network model of the spinal pattern formation network, we showed that both stronger recurrent connectivity and weaker input to the network can produce an increase in the inter-stride EMG variability. Of these two, a loss of input appears the more plausible, as both descending and sensory input to the spinal cord decrease with age. Our results thus suggest that central changes, and in particular a loss of input to the spinal cord, could contribute to the increase in motor variability with age. This leads to a testable hypothesis: increasing the input to the spinal cord should reduce EMG variability in all muscles together, whereas removing it should increase it.

## Appendix A Experimental Datasets

### Treadmill Walking

The treadmill dataset comprises multiple experimental protocols, of which only the unperturbed walking condition from protocol E3 was used in the present study. In this protocol, a group of healthy younger (*n*=19, 12 female, 27.2 ± 3.4 years) and a group of healthy older (*n*=19, 14 female, 72.3 ± 4.5 years) participants were recruited. All participants were regularly active, did not use orthotic insoles, and had no neuromuscular, musculoskeletal, head, or spinal injuries at the time of testing or within the preceding six months. Before data collection, all participants completed a treadmill warm-up lasting approximately 3–5 minutes. Participants subsequently walked unperturbed on a treadmill for six minutes at a fixed speed of 1.2 m/s for the younger adults and 1.1 m/s for the older adults. Following a minute of habituation, two one-minute EMG recordings were acquired.

Surface EMG signals were recorded from 13 muscles of the right leg: gluteus medius, gluteus maximus, tensor fasciae latae, rectus femoris, vastus medialis, vastus lateralis, semitendinosus, biceps femoris (long head), tibialis anterior, peroneus longus, gastrocnemius medialis, gastrocnemius lateralis, and soleus. Electrode placement followed the procedures described by Santuz et al. (2018, 2019). The data were collected using a 16-channel wireless bipolar EMG system (aktos, myolution GmbH, Ratingen, Germany) with foam-hydrogel snap electrodes (H124SG, Medtronic plc, Dublin, Ireland) at a sampling frequency of 2000 Hz.

Indices for the start of each of the strides were provided in the dataset, and had been identified using recordings from a 3D accelerometer mounted on the right shoe over the distal portion of the second to fourth metatarsal bones. Accelerometer data were sampled at 148 Hz and low-pass filtered using a fourth-order zero-phase Butterworth filter with a cut-off frequency of 15 Hz. Foot touchdown events were detected using the modified Foot Contact algorithm proposed by Maiwald et al. (2009).

Further details regarding the experimental protocol and data acquisition can be found in the original publication (Santuz et al., 2020) and the online dataset description (Santuz et al., 2022).

### Overground Walking

The overground dataset comprises gait recordings from 138 able-bodied adults (73 female, 51±20 years). Participants with self-reported visual impairments, an antalgic gait pattern, abnormal lower-limb mobility, or any known neurological or orthopaedic disorder affecting motor performance or balance were excluded. The complete dataset also includes 50 stroke survivors, who were excluded from the main analysis.

Participants walked along a 12-m walkway at a self-selected speed. They were instructed “to walk as usual, not to mind the markers on their body, to look forward and not to interact with anyone during the walking trials”. The experimenters aimed to record at least six steady-state walking trials, with at least three clean heel strikes of each foot on the force plates.

Surface EMG signals were recorded bilaterally from seven muscles: rectus femoris, vastus lateralis, biceps femoris, semitendinosus, tibialis anterior, gastrocnemius, and erector spinae. Electrode placement followed the SENIAM guidelines (Hermens & Roessingh Research and Development BV, 1999). The data were collected using a 16-channel wireless surface EMG system (Zerowire, Cometa, Bareggio, Italy) with disposable gel electrodes (Covidien KendallTM, 30 mm × 24 mm) at a sampling rate of 1000 Hz.

In addition, full-body kinematics were recorded using an eight-camera three-dimensional motion capture system (Vicon T10, Vicon Motion Systems Ltd., Oxford, UK) operating at 100 Hz. Reflective markers (14 mm, B&L Engineering, California, USA) were attached to bony anatomical landmarks according to the standard Plug-In Gait full-body model (Davis et al., 1991; Grood & Suntay, 1983). Ground reaction forces were measured using four embedded force plates (Advanced Mechanical Technology Inc., Watertown, MA, USA) sampled at 1000 Hz.

Further details regarding the experimental protocol and data acquisition can be found in the original publication (Van Criekinge et al., 2023b) and the online dataset description (Van Criekinge et al., 2023a).

## Appendix B Dynamical Mean-Field Theory

### Network Description

We consider the rate network

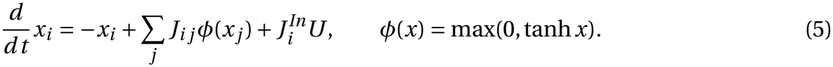

where *J*_*i j*_ contains contributions of both excitatory and inhibitory neurons. Excitatory synapses are positive half-Gaussian weights with connection probability *p*_*E*_ and scale *g*_*E*_, giving mean *m*_*E*_ and variance *v*_*E*_; inhibitory synapses are negative half-Gaussian weights with connection probability *p*_*I*_ and scale *g* _*I*_, giving mean *m*_*I*_ and variance *v*_*I*_. 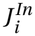 is the input weight vector with mean 0 and variance 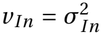, and *U* is the input signal. For this construction the mean weights scale as *O*(*N* ^−1/2^) and the variances as *O*(*N* ^−1^).

Following a finite-effective-parameter formulation, we summarise the microscopic connectivity by the macroscopic imbalance *A* and the recurrent fluctuation strength *G*:

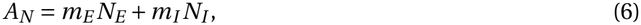

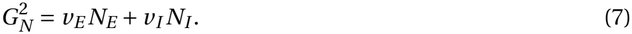

The scalar theory assumes that these combinations have finite limits 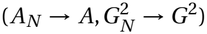. If the non-zero Gaussian scale is chosen so that the full matrix variances obey 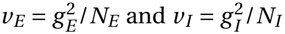, then

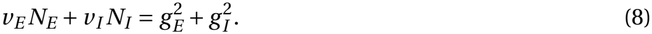

The theory below applies to parameter families for which *A*_*N*_ and 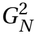 remain finite, or to finite networks described directly by their measured effective values. We will use [·] to denote time averages and ⟨·⟩ for population averages.

### Mean-Field Approximation

Under the mean-field approximation, the input to a representative neuron *i* is represented by an effective time-varying stochastic process *η*_*i*_ (t):

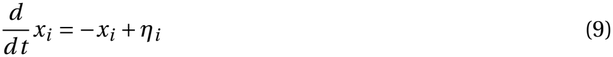

We decompose *η*_*i*_ into a static homogeneous input *µ*, a static heterogeneous field *h*_*i*_ (which differs across neurons), and a dynamic fluctuation 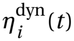:

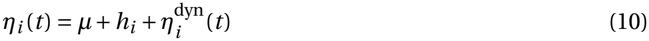

The static homogeneous input reflects the input shared by all neurons and equals:

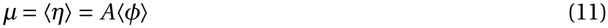

The static heterogeneous field represents neuron-to-neuron variability in the input and is distributed as *h*_*i*_ ~ *N* (0, Δ_*h*_), with:

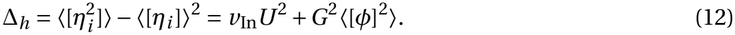

This static-field structure agrees with the static-solution derivation in De Graaf et al. (2025). The dynamic fluctuation 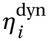 is defined as the residual, time-dependent part of the input once *µ* and *h*_*i*_ have been subtracted.

To close the system we need to express the unknown variables as explicit functions of *µ*, Δ_*h*_, and Δ(*τ*). Therefore, we first model the preactivation variable *x*_*i*_ as a Gaussian variable. The mean of *x*_*i*_ is the same as the mean of its corresponding stochastic process *η*_*i*_, i.e. *µ* + *h*_*i*_, since Equation 9 states that one variable is a low-pass filtered version of the other. We further defined the auto-covariance of *x*_*i*_ as

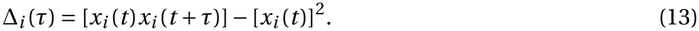

We use the short-hand notation Δ_0_ = Δ_*i*_ (0) for the zero-lag value of the autocovariance.

We can then determine the last self-consistent equation by relating the autocorrelation of *x*_*i*_ with the autocorrelation of the firing rates *C* (*τ*) using Equation 9. We start from the identity

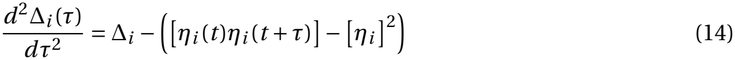

which is obtained by taking the derivative of the left hand side, and introducing Equation 9. We can then take the population average, to obtain:

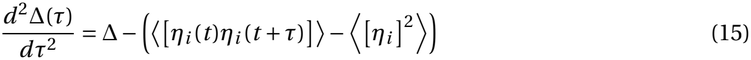

Defining

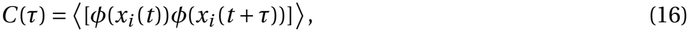

the covariance of the dynamic input is *G*^2^(*C* (*τ*) −⟨[*φ*]^2^⟩), so that

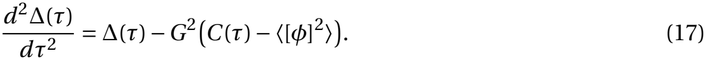

We assume that temporal correlations decay after subtracting each neuron’s time average, so Δ(*τ*) → 0 and *C* (*τ*) → *q* at long lags. In particular, *q* is the second moment of the time-averaged rates, not the square of their population mean.

### Output (Rate) Equations

With *x* modelled as a Gaussian, its firing-rate statistics reduce to Gaussian integrals:

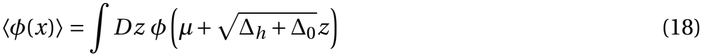

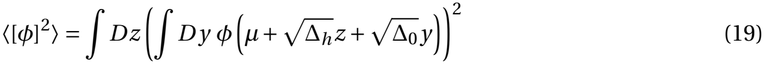

with 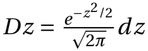. The autocorrelation additionally depends on the joint statistics of *x*(*t*) and *x*(*t* + *τ*) and is thus jointly Gaussian and fully specified by its means, variances, and covariance Δ(*τ*):

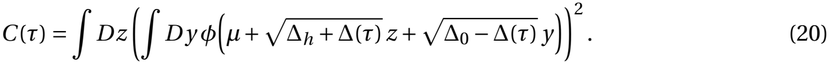

### Final Equations

#### Dynamic Summary

The theory thus reduces to six self-consistent equations. The first three describe the statistics governing the activation dynamics:

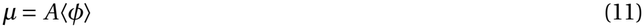

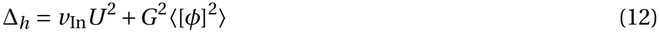

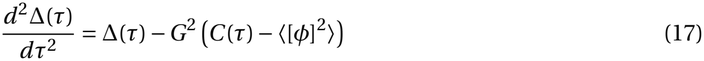

The remaining three relate these quantities to the firing-rate statistics:

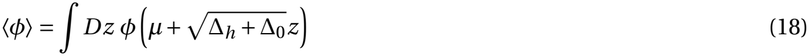

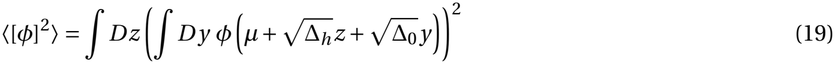

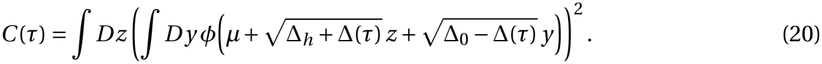

Five of these equations are algebraic relations that can be evaluated once the moments of the activation are known; the remaining equation is the non-linear ODE governing Δ(*τ*) Equation 17. Solving the full mean-field theory therefore reduces to solving this covariance equation jointly with the algebraic self-consistency conditions, iterating between them until convergence.

As a result of the DMFT, we provide the variance of the time-varying fluctuations of the firing rates of single neurons (see Figures 2 and 3), which corresponds to the quantity

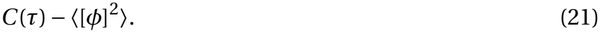

#### Static Summary

The self-consistency equations admit two classes of solutions. In the *dynamic* solution, Δ(*τ*) depends on lag and describes the decorrelation of ongoing fluctuations. In the *static* solution, Δ(*τ*) = 0 for all *τ*, and the activity is fully described by *µ* and Δ_*h*_. Which branch is realised depends on the network parameters; we solve both and use the stability analysis below to determine which applies.

The static equations are thus:

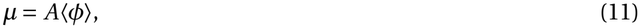

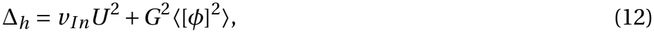

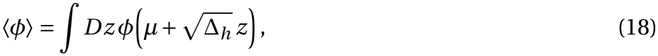

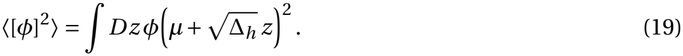

#### Solving the Covariance Equation

For the dynamical branch, we need to solve the 2nd order ODE for Δ(*τ*), which we can do using the potential trick. To build the potential, we regard *C* (*τ*) as a function of the instantaneous covariance value Δ(*τ*):

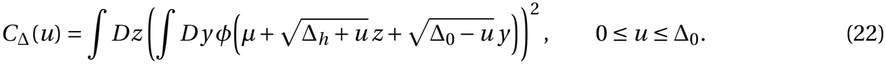

Then Equation 17 becomes

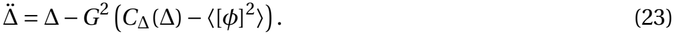

Multiplying by 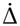 and integrating once gives a conserved mechanical energy

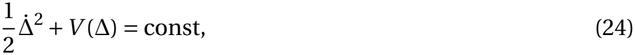

where the potential is

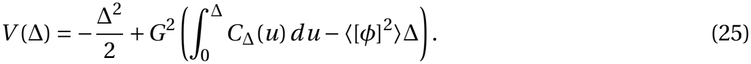

The covariance integral can be written without an explicit integral over *u*. Let Φ be an antiderivative of *φ*, Φ^′^(*x*) = *φ*(*x*), and define

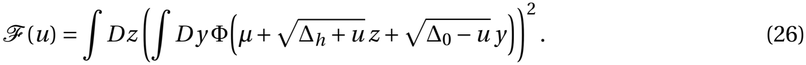

By Price’s theorem,

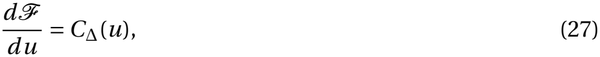

and therefore

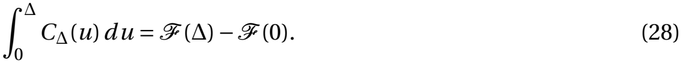

Thus the potential can be evaluated as

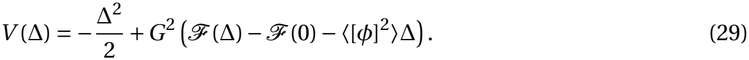

For *φ*(*x*) = max(0, tanh *x*), one may take

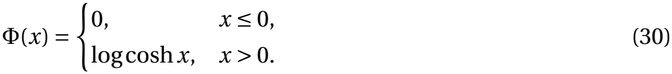

The boundary conditions imply zero velocity both at Δ = Δ_0_ and at Δ = 0, so the dynamic amplitude is selected by

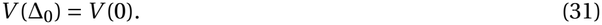

Using the antiderivative form of the potential, and remembering that *ℱ* is evaluated at fixed candidate Δ_0_, this condition is

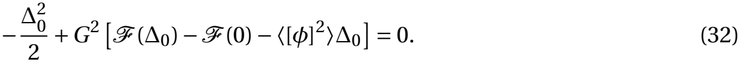

The dynamic solution is determined by the boundary conditions:

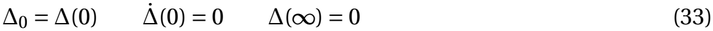

#### Stability of the Static Branch

The static solution’s linear stability is determined by the curvature of *V* (Δ) at Δ = 0. The critical (bifurcation) point satisfies

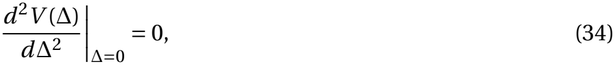

which reduces to the condition

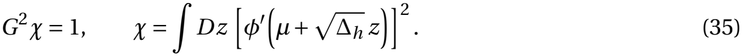

For *G*^2^*χ* < 1 the static solution is stable; for *G*^2^*χ* > 1 it loses stability and the dynamic branch becomes the relevant solution.

## Appendix C Supplementary Figures

**Figure S.1.**
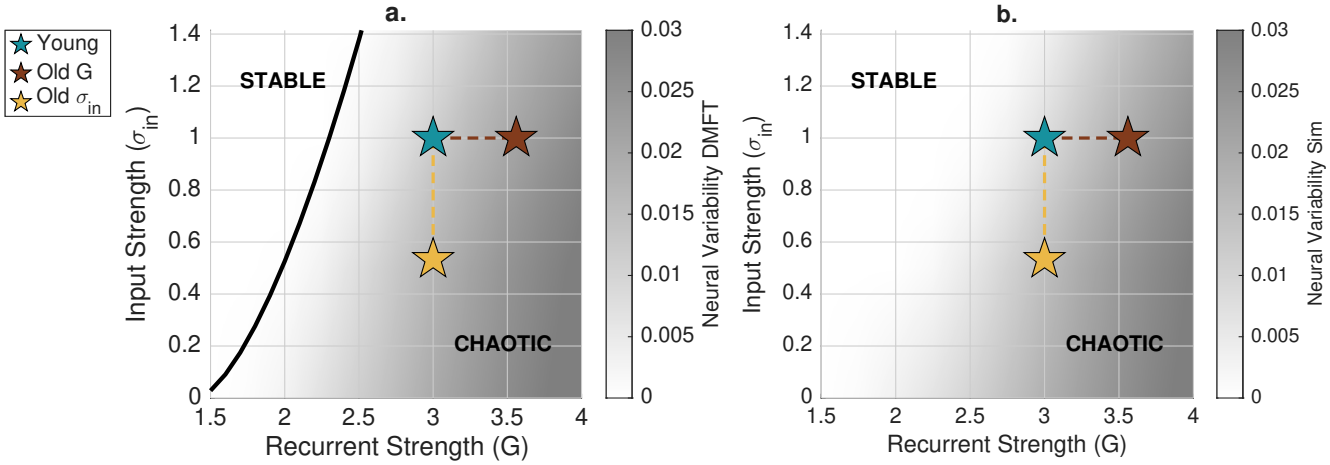
Mean-field theory predicts how recurrent and input strength control internally generated variability. **(a)**. Phase diagram from dynamical mean-field theory as a function of recurrent strength G and input strength σ_In_. The black curve separates the stable regime (fixed point, no temporal fluctuations) from the chaotic regime. **(b)** Simulated firing rate variance as a function of recurrent strength G and input strength σ_In_, acquired from extra simulations. Shading indicates the predicted (a) and simulated (b) neural variability, quantified as the temporal variance of firing rates. The blue star marks the young reference point (G = 3, σ_In_ = 1). Lines show the two parameter changes considered: increasing G and decreasing σ_In_.

**Figure S.2.**
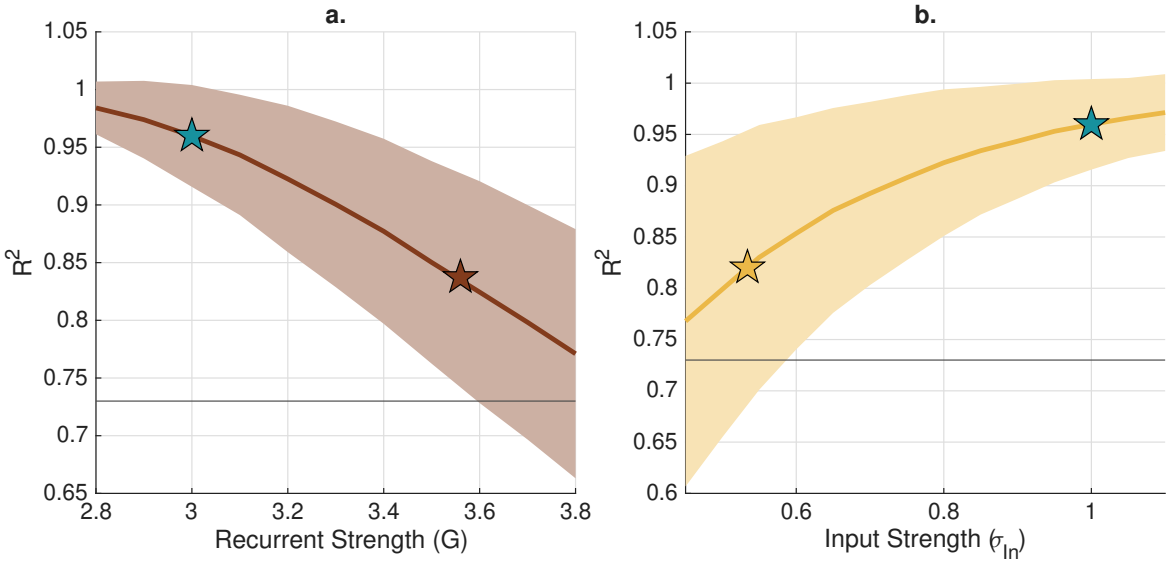
All networks maintained sufficient performance. Performance expressed as R^2^ as a function of **(a)** recurrent strength G at σ_In_ = 1 and **(b)** input strength σ_In_ at G = 3. Solid lines and shading show mean ± SD across all 456 simulated networks for each parameter setting. Stars mark the young reference point (blue) and the parameter values reproducing the experimental age difference: Old G (G = 3.563, brown) and Old σ_In_ (σ_In_ = 0.534, yellow). The horizontal line indicates the R^2^ of each subject’s mean curve with their full, unaveraged EMG time series, averaged over muscles and subjects.

**Figure S.3.**
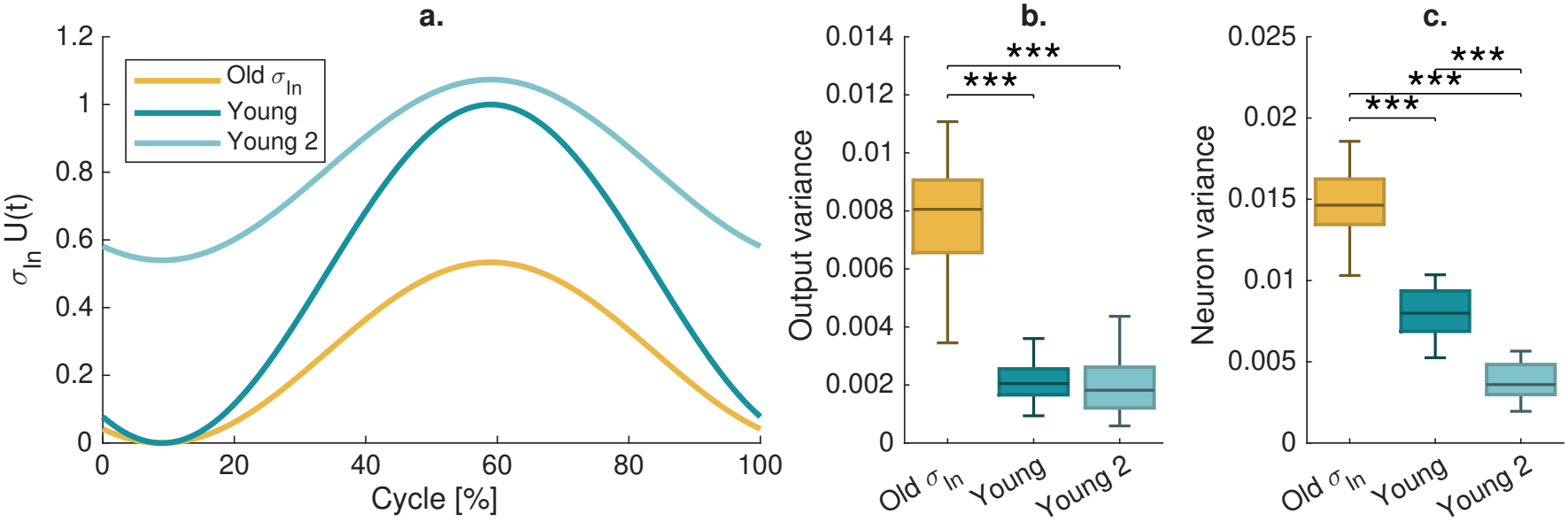
A constant change in the sinusoidal input reproduces the age effect as well as a change in rhythmic input, but with different neuron variance. Starting from the Old σ_In_ value (σ_In_ = 0.534) and increasing the constant offset of the sinusoidal input from 0.5 to 1.511 brought the output variability back to the level of the young condition. **(a)** External input contribution (σ_In_U (t)) over the gait cycle for the Young reference (σ_In_ = 1, offset 0.5; dark blue), the Old σ_In_ condition (σ_In_ = 0.534, offset 0.5; yellow) and the new Young condition (σ_In_ = 0.534, offset 1.511; light blue). **(b)** Boxplots of the simulated inter-stride output variance for the three conditions, analogous to Figure 4a. **(c)** Boxplots of the inter-stride variance of the neural firing rates for the three conditions. Asterisks indicate significant pairwise differences (two-tailed Mann–Whitney U-test, Holm–Bonferroni corrected; *p < 0.05, **p < 0.01, ***p < 0.001).

## Notes

### Competing Interest Statement

The authors have declared no competing interest.

## References

Awai, L., & Curt, A. (2014). Intralimb coordination as a sensitive indicator of motor-control impairment after spinal cord injury. Frontiers in Human Neuroscience, 8. 10.3389/fnhum.2014.00148

Bailey, C. A., Porta, M., Pilloni, G., Arippa, F., Pau, M., & Côté, J. N. (2019). Sex-independent and dependent effects of older age on cycle-to-cycle variability of muscle activation during gait. Experimental Gerontology, 124, 110656. 10.1016/j.exger.2019.110656

Balasubramanian, C. K., Neptune, R. R., & Kautz, S. A. (2009). Variability in spatiotemporal step characteristics and its relationship to walking performance post-stroke. Gait & Posture, 29(3), 408–414. 10.1016/j.gaitpost.2008.10.061

Beauchet, O., Allali, G., Annweiler, C., Bridenbaugh, S., Assal, F., Kressig, R. W., & Herrmann, F. R. (2009). Gait Variability among Healthy Adults: Low and High Stride-to-Stride Variability Are Both a Reflection of Gait Stability. Gerontology, 55(6), 702–706. 10.1159/000235905

Beauchet, O., Annweiler, C., Lecordroch, Y., Allali, G., Dubost, V., Herrmann, F. R., & Kressig, R. W. (2009). Walking speed-related changes in stride time variability: Effects of decreased speed. Journal of NeuroEngineering and Rehabilitation, 6(1), 32. 10.1186/1743-0003-6-32

Brach, J. S., Studenski, S., Perera, S., VanSwearingen, J. M., & Newman, A. B. (2008). Stance time and step width variability have unique contributing impairments in older persons. Gait & Posture, 27(3), 431–439. 10.1016/j.gaitpost.2007.05.016

Callisaya, M. L., Blizzard, L., McGinley, J. L., Schmidt, M. D., & Srikanth, V. K. (2010). Sensorimotor Factors Affecting Gait Variability in Older People–A Population-Based Study. The Journals of Gerontology Series A: Biological Sciences and Medical Sciences, 65A(4), 386–392. 10.1093/gerona/glp184

Castro, R. W., Lopes, M. C., Settlage, R. E., & Valdez, G. (2023). Aging alters mechanisms underlying voluntary movements in spinal motor neurons of mice, primates, and humans. JCI Insight, 8(9), e168448. 10.1172/jci.insight.168448

Castronovo, A. M., Mrachacz-Kersting, N., Stevenson, A. J. T., Holobar, A., Enoka, R. M., & Farina, D. (2018). Decrease in force steadiness with aging is associated with increased power of the common but not independent input to motor neurons. Journal of Neurophysiology, 120(4), 1616–1624. 10.1152/jn.00093.2018

Centner, C., Ritzmann, R., Marusic, U., & Hughes, L. (2026). Variability in spatial and temporal gait dynamics during aging: A narrative review on the role of the neural system. Archives of Gerontology and Geriatrics, 144, 106189. 10.1016/j.archger.2026.106189

Cheung, S. W., & Fogarty, M. J. (2026). The evidence for old age motor neuron death: A scoping review. Physiological Reports, 14(11), e70967. 10.14814/phy2.70967

Clark, D. J., Hawkins, K. A., Winesett, S. P., Cox, B. A., Pesquera, S., Miles, J. W., Fuller, D. D., & Fox, E. J. (2022). Enhancing Locomotor Learning With Transcutaneous Spinal Electrical Stimulation and Somatosensory Augmentation: A Pilot Randomized Controlled Trial in Older Adults. Frontiers in Aging Neuroscience, 14, 837467. 10.3389/fnagi.2022.837467

Davis, R. B., Õunpuu, S., Tyburski, D., & Gage, J. R. (1991). A gait analysis data collection and reduction technique. Human Movement Science, 10(5), 575–587. 10.1016/0167-9457(91)90046-Z

Delcomyn, F. (1980). Neural Basis of Rhythmic Behavior in Animals. Science, 210(4469), 492–498. 10.1126/science.7423199

Dingwell, J. B., Cusumano, J. P., Cavanagh, P. R., & Sternad, D. (2001). Local Dynamic Stability Versus Kinematic Variability of Continuous Overground and Treadmill Walking. Journal of Biomechanical Engineering, 123(1), 27–32. 10.1115/1.1336798

Dubbeldam, R., Lee, Y. Y., Pennone, J., Mochizuki, L., & Le Mouel, C. (2023). Systematic review of candidate prognostic factors for falling in older adults identified from motion analysis of challenging walking tasks. European Review of Aging and Physical Activity, 20(1), 2. 10.1186/s11556-023-00312-9

Eyre, J. A., Taylor, J. P., Villagra, F., Smith, M., & Miller, S. (2001). Evidence of activity-dependent withdrawal of corticospinal projections during human development. Neurology, 57(9), 1543–1554. 10.1212/WNL.57.9.1543

Feeney, D. F., Mani, D., & Enoka, R. M. (2018). Variability in common synaptic input to motor neurons modulates both force steadiness and pegboard time in young and older adults. The Journal of Physiology, 596(16), 3793–3806. 10.1113/JP275658

Galica, A. M., Kang, H. G., Priplata, A. A., D’Andrea, S. E., Starobinets, O. V., Sorond, F. A., Cupples, L. A., & Lipsitz, L. A. (2009). Subsensory vibrations to the feet reduce gait variability in elderly fallers. Gait & Posture, 30(3), 383–387. 10.1016/j.gaitpost.2009.07.005

Gamwell, H. E., Wait, S. O., Royster, J. T., Ritch, B. L., Powell, S. C., & Skinner, J. W. (2022). Aging and Gait Function: Examination of Multiple Factors that Influence Gait Variability. Gerontology and Geriatric Medicine, 8, 23337214221080304. 10.1177/23337214221080304

Geertsen, S. S., Willerslev-Olsen, M., Lorentzen, J., & Nielsen, J. B. (2017). Development and aging of human spinal cord circuitries. Journal of Neurophysiology, 118(2), 1133–1140. 10.1152/jn.00103.2017

Graaf, M. L. de, Wagner, H., Mochizuki, L., & Le Mouel, C. (2025). Decreased spinal inhibition leads to undiversified locomotor patterns. Biological Cybernetics, 119, 12. 10.1007/s00422-025-01011-7

Granata, K. P., Padua, D. A., & Abel, M. F. (2005). Repeatability of surface EMG during gait in children. Gait & Posture, 22(4), 346–350. 10.1016/j.gaitpost.2004.11.014

Grillner, S., Ekeberg, Ö., El Manira, A., Lansner, A., Parker, D., Tegnér, J., & Wallén, P. (1998). Intrinsic function of a neuronal network — a vertebrate central pattern generator. Brain Research Reviews, 26(2-3), 184–197. 10.1016/S0165-0173(98)00002-2

Grillner, S., & Wallén, P. (1985). Central Pattern Generators for Locomotion, with Special Reference to Vertebrates. Annual Review of Neuroscience, 8(1), 233–261. 10.1146/annurev.ne.08.030185.001313

Grood, E. S., & Suntay, W. J. (1983). A Joint Coordinate System for the Clinical Description of Three-Dimensional Motions: Application to the Knee. Journal of Biomechanical Engineering, 105(2), 136–144. 10.1115/1.3138397

Guimaraes, R. M., & Isaacs, B. (1980). Characteristics of the gait in old people who fall. International Rehabilitation Medicine, 2(4), 177–180. 10.3109/09638288009163984

Guo, Y., Jones, E. J., Škarabot, J., Inns, T. B., Phillips, B. E., Atherton, P. J., & Piasecki, M. (2024). Common synaptic inputs and persistent inward currents of vastus lateralis motor units are reduced in older male adults. GeroScience, 46(3), 3249–3261. 10.1007/s11357-024-01063-w

Hausdorff, J. M., Zemany, L., Peng, C.-K., & Goldberger, A. L. (1999). Maturation of gait dynamics: Strideto-stride variability and its temporal organization in children. Journal of Applied Physiology, 86(3), 1040–1047. 10.1152/jappl.1999.86.3.1040

Hausdorff, J. M., Rios, D. A., & Edelberg, H. K. (2001). Gait variability and fall risk in community-living older adults: A 1-year prospective study. Archives of Physical Medicine and Rehabilitation, 82(8), 1050–1056. 10.1053/apmr.2001.24893

Haykin, S. S. (2014). Adaptive filter theory (Fifth). Pearson.

Hermens, H. J., & Roessingh Research and Development BV (Eds.). (1999). European recommendations for surface ElectroMyoGraphy: Results of the SENIAM project.

Hollman, J. H., Kovash, F. M., Kubik, J. J., & Linbo, R. A. (2007). Age-related differences in spatiotemporal markers of gait stability during dual task walking. Gait & Posture, 26(1), 113–119. 10.1016/j.gaitpost.2006.08.005

Hollman, J. H., Watkins, M. K., Imhoff, A. C., Braun, C. E., Akervik, K. A., & Ness, D. K. (2016). A comparison of variability in spatiotemporal gait parameters between treadmill and overground walking conditions. Gait & Posture, 43, 204–209. 10.1016/j.gaitpost.2015.09.024

Hunter, S. K., Pereira, H. M., & Keenan, K. G. (2016). The aging neuromuscular system and motor performance. Journal of Applied Physiology, 121(4), 982–995. 10.1152/japplphysiol.00475.2016

Huttenlocher, P. R., & Dabholkar, A. S. (1997). Regional differences in synaptogenesis in human cerebral cortex. The Journal of Comparative Neurology, 387(2), 167–178. 10.1002/(SICI)1096-9861(19971020)387:2<167::AID-CNE1>3.0.CO;2-Z

Ijspeert, A. J. (2008). Central pattern generators for locomotion control in animals and robots: A review. Neural Networks, 21(4), 642–653. 10.1016/j.neunet.2008.03.014

Ivanenko, Y. P., Poppele, R. E., & Lacquaniti, F. (2006). Spinal Cord Maps of Spatiotemporal Alpha-Motoneuron Activation in Humans Walking at Different Speeds. Journal of Neurophysiology, 95(2), 602–618. 10.1152/jn.00767.2005

Jaeger, H. (2001). The “echo state” approach to analysing and training recurrent neural networks – with an Erratum note (GMD Report No. 148). GMD - German National Research Institute for Computer Science. https://www.ai.rug.nl/minds/uploads/EchoStatesTechRep.pdf

Jayakody, O., Breslin, M., Srikanth, V., & Callisaya, M. (2018). Medical, Sensorimotor and Cognitive Factors Associated With Gait Variability: A Longitudinal Population-Based Study. Frontiers in Aging Neuroscience, 10, 419. 10.3389/fnagi.2018.00419

Kang, H. G., & Dingwell, J. B. (2008). Separating the effects of age and walking speed on gait variability. Gait & Posture, 27(4), 572–577. 10.1016/j.gaitpost.2007.07.009

Kang, H. G., & Dingwell, J. B. (2009). Dynamics and stability of muscle activations during walking in healthy young and older adults. Journal of Biomechanics, 42(14), 2231–2237. 10.1016/j.jbiomech.2009.06.038

Khaliliyan, H., Bahramizadeh, M., & Sadeghi-demneh, E. (2026). Efficacy of tactile stimulation via vibratory ankle supports and insoles on proprioception and balance in functional ankle instability: An exploratory four-armed randomized trial. Scientific Reports. 10.1038/s41598-026-75539-4

Kido, A., Tanaka, N., & Stein, R. B. (2004). Spinal excitation and inhibition decrease as humans age. Canadian Journal of Physiology and Pharmacology, 82(4), 238–248. 10.1139/y04-017

Kiehn, O. (2016). Decoding the organization of spinal circuits that control locomotion. Nature Reviews Neuroscience, 17(4), 224–238. 10.1038/nrn.2016.9

Koh, T. H., & Eyre, J. A. (1988). Maturation of corticospinal tracts assessed by electromagnetic stimulation of the motor cortex. Archives of Disease in Childhood, 63(11), 1347–1352. 10.1136/adc.63.11.1347

Kowalski, E., Catelli, D. S., & Lamontagne, M. (2022). Gait variability between younger and older adults: An equality of variance analysis. Gait & Posture, 95, 176–182. 10.1016/j.gaitpost.2022.04.022

Kullberg, S., Ramirez-Leon, V., Johnson, H., & Ulfhake, B. (1998). Decreased Axosomatic Input to Motoneurons and Astrogliosis in the Spinal Cord of Aged Rats. The Journals of Gerontology Series A: Biological Sciences and Medical Sciences, 53A(5), B369–B379. 10.1093/gerona/53A.5.B369

Labanca, L., Mosca, M., Ghislieri, M., Agostini, V., Knaflitz, M., & Benedetti, M. G. (2021). Muscle activations during functional tasks in individuals with chronic ankle instability: A systematic review of electromyographical studies. Gait & Posture, 90, 340–373. 10.1016/j.gaitpost.2021.09.182

Laidlaw, D. H., Bilodeau, M., & Enoka, R. M. (2000). Steadiness is reduced and motor unit discharge is more variable in old adults. Muscle & Nerve, 23(4), 600–612. 10.1002/(SICI)1097-4598(200004)23:4<600::AID-MUS20>3.0.CO;2-D

Landelle, C., Kinany, N., St-Onge, S., Lungu, O., Van De Ville, D., Misic, B., Marchand-Pauvert, V., De Leener, B., & Doyon, J. (2026). Spinal cord structural and functional architecture and its shared organization with the brain across the adult lifespan. Nature Communications, 17. 10.1038/s41467-026-71963-2

Leys, C., Ley, C., Klein, O., Bernard, P., & Licata, L. (2013). Detecting outliers: Do not use standard deviation around the mean, use absolute deviation around the median. Journal of Experimental Social Psychology, 49(4), 764–766. 10.1016/j.jesp.2013.03.013

Maiwald, C., Sterzing, T., Mayer, T., & Milani, T. (2009). Detecting foot-to-ground contact from kinematic data in running. Footwear Science, 1(2), 111–118. 10.1080/19424280903133938

Maki, B. E. (1997). Gait changes in older adults: Predictors of falls or indicators of fear. Journal of the American Geriatrics Society, 45(3), 313–320. 10.1111/j.1532-5415.1997.tb00946.x

Martin, K. L., Blizzard, L., Wood, A. G., Srikanth, V., Thomson, R., Sanders, L. M., & Callisaya, M. L. (2013). Cognitive Function, Gait, and Gait Variability in Older People: A Population-Based Study. The Journals of Gerontology: Series A, 68(6), 726–732. 10.1093/gerona/gls224

Maxwell, N., Castro, R. W., Sutherland, N. M., Vaughan, K. L., Szarowicz, M. D., De Cabo, R., Mattison, J. A., & Valdez, G. (2018). α-Motor neurons are spared from aging while their synaptic inputs degenerate in monkeys and mice. Aging Cell, 17(2), e12726. 10.1111/acel.12726

McCrea, D. A., & Rybak, I. A. (2008). Organization of mammalian locomotor rhythm and pattern generation. Brain Research Reviews, 57(1), 134–146. 10.1016/j.brainresrev.2007.08.006

McCrum, C., Lucieer, F., Van De Berg, R., Willems, P., Pérez Fornos, A., Guinand, N., Karamanidis, K., Kingma, H., & Meijer, K. (2019). The walking speed-dependency of gait variability in bilateral vestibulopathy and its association with clinical tests of vestibular function. Scientific Reports, 9(1), 18392. 10.1038/s41598-019-54605-0

Mileti, I., Serra, A., Wolf, N., Munoz-Martel, V., Ekizos, A., Palermo, E., Arampatzis, A., & Santuz, A. (2020). Muscle Activation Patterns Are More Constrained and Regular in Treadmill Than in Overground Human Locomotion. Frontiers in Bioengineering and Biotechnology, 8. 10.3389/fbioe.2020.581619

Moreno Jaramillo, J., McDonnell, P., Grimmitt, A., Hoogkamer, W., & Martini, D. N. (2026). Gait variability and local dynamic stability are exacerbated by age and visual cues. PeerJ, 14, e21157. 10.7717/peerj.21157

Park, Y., & Bae, Y. (2024). Increased Variability in Lower Limb Muscle Activation Is Observed with Increasing Walking Speed in Fall-Risk Older Adults. Life, 14(12), 1551. 10.3390/life14121551

Petersen, T. H., Kliim-Due, M., Farmer, S. F., & Nielsen, J. B. (2010). Childhood development of common drive to a human leg muscle during ankle dorsiflexion and gait. The Journal of Physiology, 588(22), 4387–4400. 10.1113/jphysiol.2010.195735

Piasecki, M., Ireland, A., Jones, D. A., & McPhee, J. S. (2016). Age-dependent motor unit remodelling in human limb muscles. Biogerontology, 17(3), 485–496. 10.1007/s10522-015-9627-3

Rajan, K., Abbott, L. F., & Sompolinsky, H. (2010). Stimulus-dependent suppression of chaos in recurrent neural networks. Physical Review E, 82(1), 011903. 10.1103/PhysRevE.82.011903

Roeder, L., Boonstra, T. W., & Kerr, G. K. (2020). Corticomuscular control of walking in older people and people with Parkinson’s disease. Scientific Reports, 10(1), 2980. 10.1038/s41598-020-59810-w

Rössler, R., Wagner, J., Knaier, R., Rommers, N., Kressig, R. W., Schmidt-Trucksäss, A., & Hinrichs, T. (2024). Spatiotemporal gait characteristics across the adult lifespan: Reference values from a healthy population – Analysis of the COmPLETE cohort study. Gait & Posture, 109, 101–108. 10.1016/j.gaitpost.2024.01.005

Rybak, I. A., Shevtsova, N. A., Lafreniere-Roula, M., & McCrea, D. A. (2006). Modelling spinal circuitry involved in locomotor pattern generation: Insights from deletions during fictive locomotion. The Journal of Physiology, 577(Pt 2), 617–639. 10.1113/jphysiol.2006.118703

Santuz, A., Akay, T., Mayer, W. P., Wells, T. L., Schroll, A., & Arampatzis, A. (2019). Modular organization of murine locomotor pattern in the presence and absence of sensory feedback from muscle spindles. The Journal of Physiology, 597(12), 3147–3165. 10.1113/JP277515

Santuz, A., Brüll, L., Ekizos, A., Schroll, A., Eckardt, N., Kibele, A., Schwenk, M., & Arampatzis, A. (2020). Neuromotor Dynamics of Human Locomotion in Challenging Settings. iScience, 23(1), 100796. 10.1016/j.isci.2019.100796

Santuz, A., Brüll, L., Ekizos, A., Schroll, A., Eckardt, N., Kibele, A., Schwenk, M., & Arampatzis, A. (2022, June). Neuromotor dynamics of human locomotion in challenging settings. 10.5281/ZENODO.6655799

Santuz, A., Ekizos, A., Janshen, L., Mersmann, F., Bohm, S., Baltzopoulos, V., & Arampatzis, A. (2018). Modular Control of Human Movement During Running: An Open Access Data Set. Frontiers in Physiology, 9, 1509. 10.3389/fphys.2018.01509

Sato, S. D., & Choi, J. T. (2022). Corticospinal drive is associated with temporal walking adaptation in both healthy young and older adults. Frontiers in Aging Neuroscience, 14, 920475. 10.3389/fnagi.2022.920475

Schmitt, A. C., Baudendistel, S. T., Lipat, A. L., White, T. A., Raffegeau, T. E., & Hass, C. J. (2021). Walking indoors, outdoors, and on a treadmill: Gait differences in healthy young and older adults. Gait & Posture, 90, 468–474. 10.1016/j.gaitpost.2021.09.197

Sen, P. K. (1968). Estimates of the Regression Coefficient Based on Kendall’s Tau. Journal of the American Statistical Association, 63(324), 1379–1389. 10.1080/01621459.1968.10480934

Skiadopoulos, A., Moore, E. E., Sayles, H. R., Schmid, K. K., & Stergiou, N. (2020). Step width variability as a discriminator of age-related gait changes. Journal of NeuroEngineering and Rehabilitation, 17(1), 41. 10.1186/s12984-020-00671-9

Sohn, W. J., Tan, A. Q., Hayes, H. B., Pochiraju, S., Deffeyes, J., & Trumbower, R. D. (2018). Variability of Leg Kinematics during Overground Walking in Persons with Chronic Incomplete Spinal Cord Injury. Journal of Neurotrauma, 35(21), 2519–2529. 10.1089/neu.2017.5538

Sompolinsky, H., Crisanti, A., & Sommers, H. J. (1988). Chaos in Random Neural Networks. Physical Review Letters, 61(3), 259–262. 10.1103/PhysRevLett.61.259

Spedden, M. E., Choi, J. T., Nielsen, J. B., & Geertsen, S. S. (2019). Corticospinal control of normal and visually guided gait in healthy older and younger adults. Neurobiology of Aging, 78, 29–41. 10.1016/j.neurobiolaging.2019.02.005

Stergiou, N., & Decker, L. M. (2011). Human movement variability, nonlinear dynamics, and pathology: Is there a connection? Human Movement Science, 30(5), 869–888. 10.1016/j.humov.2011.06.002

Sussillo, D., & Abbott, L. F. (2009). Generating Coherent Patterns of Activity from Chaotic Neural Networks. Neuron, 63(4), 544–557. 10.1016/j.neuron.2009.07.018

Takasu, S., & Aoyagi, T. (2024). Suppression of chaos in a partially driven recurrent neural network. Physical Review Research, 6(1), 013172. 10.1103/PhysRevResearch.6.013172

Van Criekinge, T., Saeys, W., Truijen, S., Vereeck, L., Sloot, L. H., & Hallemans, A. (2023a). A full-body motion capture gait dataset of 138 able-bodied adults across the life span and 50 stroke survivors. 10.6084/M9.FIGSHARE.C.6503791.V1

Van Criekinge, T., Saeys, W., Truijen, S., Vereeck, L., Sloot, L. H., & Hallemans, A. (2023b). A full-body motion capture gait dataset of 138 able-bodied adults across the life span and 50 stroke survivors. Scientific Data, 10(1), 852. 10.1038/s41597-023-02767-y

Verstraeten, D., Schrauwen, B., D’Haene, M., & Stroobandt, D. (2007). An experimental unification of reservoir computing methods. Neural Networks, 20(3), 391–403. 10.1016/j.neunet.2007.04.003

Wang, Y., Mukaino, M., Ohtsuka, K., Otaka, Y., Tanikawa, H., Matsuda, F., Tsuchiyama, K., Yamada, J., & Saitoh, E. (2020). Gait characteristics of post-stroke hemiparetic patients with different walking speeds. International Journal of Rehabilitation Research, 43(1), 69–75. 10.1097/MRR.0000000000000391

Wuehr, M., Schniepp, R., Schlick, C., Huth, S., Pradhan, C., Dieterich, M., Brandt, T., & Jahn, K. (2014). Sensory loss and walking speed related factors for gait alterations in patients with peripheral neuropathy. Gait & Posture, 39(3), 852–858. 10.1016/j.gaitpost.2013.11.013

Wyffels, F., & Schrauwen, B. (2009). Design of a Central Pattern Generator Using Reservoir Computing for Learning Human Motion. 2009 Advanced Technologies for Enhanced Quality of Life, 118–122. 10.1109/AT-EQUAL.2009.32

Zhu, M., Van Stiphout, L., Marcellis, R., Senden, R., Karabulut, M., Willems, P., Janssen, M., Pérez Fornos, A., Guinand, N., Meijer, K., Van De Berg, R., & McCrum, C. (2026). Unperturbed and perturbed gait variability is increased in bilateral vestibulopathy compared with age- and sex-matched healthy participants. Journal of Neurophysiology, 136(1), 253–260. 10.1152/jn.00087.2026

